# Regional brain atrophy as a neuroanatomical signature of Alzheimer’s disease progression in Down syndrome: A multi-site study

**DOI:** 10.64898/2026.12.23.776209

**Authors:** Natalie D. DiProspero, Whitney J. Tang, Dana M. Parker, Lisa M. Taylor, Jason Bock, Liv McMillan, H. Diana Rosas, Beau M. Ances, Benjamin L. Handen, Wayne Silverman, Ira T. Lott, Mark Mapstone, Elizabeth Head, Bradley T. Christian, Adam M. Brickman, Michael A. Yassa, Alzheimer’s Biomarker Consortium–Down Syndrome (ABC-DS)

## Abstract

**Background:** Adults with Down syndrome (DS) face a near-universal risk of Alzheimer’s disease (AD). Neurodegeneration is a key feature of AD progression, but it remains unclear which regional brain volume changes mark the transition from cognitive stability to impairment in DS and how these changes relate to cognitive outcomes.

**Methods:** We analyzed T1-weighted images from 232 participants in the Alzheimer’s Biomarker Consortium–Down Syndrome study: 202 individuals who were cognitively stable (CS) and 30 individuals with cognitive impairment (CI). FreeSurfer-derived regional volumes were harmonized and normalized by intracranial volume. Volume differences across clinical status groups and associations with global cognition and episodic memory were assessed.

**Results:** The CI group had smaller volumes in 14 subcortical, temporal, parietal, and frontal regions and greater choroid plexus volume. Among these, amygdala and middle temporal gyrus volumes best classified clinical status. Volume-cognition relationships were restricted to memory-related temporal lobe regions supporting memory in the CS group but extended across frontal, parietal, limbic, and striatal regions in the CI group, reflecting impairment across multiple cognitive domains.

**Discussion:** Amygdala and temporal cortex atrophy are reliable volumetric markers of symptomatic AD-DS. The dissociation between brain-behavior associations restricted to the temporal lobe in the CS group and widespread cortical associations in the CI group parallels the progressive expansion of AD pathology across the clinical spectrum. Larger choroid plexus volume in the CI group represents a novel finding warranting further investigation. These results provide a structural reference for biomarker development and disease monitoring in AD-DS.

## 1. INTRODUCTION

Nearly all adults with Down syndrome (DS) will develop Alzheimer’s disease (AD) neuropathology by age 40 (1), with clinical impairment typically emerging before age 60 (2). In addition to the accumulation of amyloid and tau pathology, neurodegeneration is a hallmark of AD in DS. Identifying the spatial extent of atrophy both preclinically and after symptom onset, as well as the relationship between atrophy and cognition at different clinical stages, remains a primary challenge for AD biomarker development in this population. MRI-derived volumetric measures provide a vital *in vivo* estimate of macroscopic changes in brain structure, which are thought to reflect underlying synaptic and neuronal loss. However, identifying these AD-specific signals is complicated by the fact that such neurodegeneration is overlaid upon a lifelong history of altered neurodevelopment and pervasive age-related decline (3,4).

Critically, evidence revealing the spatial overlap between regional atrophy and AD pathology has helped to identify vulnerable brain structures that may serve as markers of disease progression. Limbic regions such as the hippocampus, amygdala, and entorhinal cortex are known sites of early neurofibrillary tangle pathology (5,6), and atrophy in these areas occurs both prior to and following the onset of clinical symptoms (7–11).

The topography of neurodegeneration in DS extends beyond the medial temporal lobe. Frontal, parietal, and lateral and inferior temporal cortex volumes decline with age in adults with DS who are asymptomatic for cognitive impairment (12–14). These association areas, which are considered “AD signature regions” in neurotypical individuals (15) and include the precuneus and posterior cingulate cortex, exhibit progressive atrophy that tracks with both beta-amyloid deposition (16,17) and clinical progression (18,19) in AD-DS. Beyond parenchymal volume loss, emerging evidence also implicates changes in non-neuronal structures such as the choroid plexus in AD pathophysiology (20,21).

Regional atrophy is well-documented in AD-DS, but it has not yet been tested whether associations between gray matter volume and cognition differ before and after clinical impairment, particularly with respect to regional and cognitive domain specificity. Structural changes within the temporal lobe are widely understood to underlie memory impairment and are often detectable before overt symptom onset (3,11,13,22). However, conflicting findings, such as a recent study that failed to detect associations between cortical thickness and episodic memory in asymptomatic DS (19), underscore the nuance of timing and regional specificity when investigating these relationships. Moreover, the limited data suggests that the link between neurodegeneration and global cognition may only emerge in symptomatic individuals with widespread atrophy (23). This implies that composite measures of cognition may lack the sensitivity of domain-specific memory tasks related to early neurodegenerative change. Consequently, the absence of a validated, age-independent neuroanatomical model that specifically links structural decline to cognitive performance at different clinical stages remains a critical bottleneck in the development of sensitive biomarkers of AD-DS progression.

To address this gap, we utilized the Alzheimer’s Biomarker Consortium – Down Syndrome (ABC-DS) cohort to establish a high-resolution neuroanatomical characterization of AD in DS across the clinical spectrum. Our primary goals were to identify the regional volumetric signatures that distinguish symptomatic from asymptomatic DS and to determine how region-specific atrophy correlates with global cognition and episodic memory depending on clinical status. Unlike prior work, this study establishes a spatial framework of atrophy-cognition relationships across clinical stages and provides a reference map for the neuroanatomical correlates of AD clinical progression, offering a benchmark for future biomarker validation and disease monitoring in the DS population.

## 2. METHODS

### 2.1. Participants

Participants were enrolled in the ABC-DS study and underwent neuroimaging and neuropsychological assessments (24,25). Participants with all levels of intellectual disability (mild, moderate, and severe) were eligible to be included in the analysis. All research procedures were reviewed and approved by the institutional review boards of all collaborating institutions (University of Pittsburgh, University of Wisconsin–Madison, Washington University in St. Louis, University of Cambridge, Columbia University Irving Medical Center, Massachusetts General Hospital, University of California, Irvine, University of Kentucky, and University of Kansas) and were performed in accordance with the Declaration of Helsinki. Informed consent, as well as assent, was obtained from all participants and/or their legally authorized representatives.

### 2.2. MRI acquisition

Data were acquired on harmonized 3T MRI following protocols put forth by the Alzheimer’s Disease Neuroimaging Initiative. A Siemens Prisma scanner was used at University of Pittsburgh, Washington University in St. Louis, Columbia University Irving Medical Center, Massachusetts General Hospital, University of California, Irvine, and University of Kentucky, and a Siemens Skyra scanner was used at University of Kansas. A T1-weighted MPRAGE anatomic scan was collected with the following parameters: repetition time (TR) = 2300 ms, echo time (TE) = 2.98 ms, inversion time (TI) = 900 ms, flip angle = 9°, voxel size = 1.0 × 1.0 × 1.0 mm^3^. A GE Discovery scanner was used at University of Wisconsin–Madison to collect a T1-weighted IR-FSPGR anatomic scan with the following parameters: TR = 7.388 ms, TE = 3.064 ms, TI = 400 ms, flip angle = 11°, voxel size = 1.0 × 1.0 × 1.0 mm^3^. A GE Signa scanner was used at University of Cambridge to collect a T1-weighted IR-FSPGR anatomic scan with the following parameters: TR = 7.688 ms, TE = 3.12 ms, TI = 400 ms, flip angle = 11°, voxel size = 1.0 × 1.0 × 1.0 mm^3^.

### 2.3. Structural image processing and analysis

T1-weighted images were processed using FreeSurfer 7.4 (26). Spatial normalization was performed to map participant data to the MNI152 template. Cortical reconstruction was performed to parcellate each T1-weighted image into 43 regions of interest (ROIs) based on the Desikan-Killiany atlas (27). Participants with estimated total intracranial volume (eTIV) that was greater than three mean absolute deviations above or below the mean were excluded. Visual assessment of FreeSurfer segmentations was performed on participants whose regional volume estimates were flagged as outliers (see Supplementary Methods for outlier detection protocol). Participants with excessive motion artifacts or errors in registration or segmentation were excluded. Left and right volumes were combined to create a single bilateral volume for each ROI.

ComBat harmonization was used to adjust ROI volumes for the batch effect of study site (28). University of Wisconsin–Madison was selected as the reference site because it had the largest number of participants, the majority of whom were cognitively stable, and was well-balanced across age and sex covariates (29,30). The distributions of the remaining study sites were realigned to that reference site. Age, sex, and clinical status were included as covariates. ComBat-adjusted ROI volumes were normalized by dividing each participant’s measure by their eTIV.

### 2.4. Neuropsychological assessments

The Down Syndrome Mental Status Exam (DSMSE) is an adapted version of the MMSE that assesses orientation, personal information, short-term memory, language, visuospatial construction, and praxis (31). An expanded version of the DSMSE that included memory for nine common objects was used (32). A lower total score indicated worse global cognition.

Episodic memory was assessed using a modified version of the Cued Recall Test (mCRT) validated for use in people with intellectual disability. The mCRT is sensitive to preclinical and clinical AD in people with DS (33,34). Administration of the mCRT has been described previously (11). The total recall score (TRS) was the sum of the free recall score (FRS) and cued recall score (CRS) across three 12-item trials, resulting in a maximum score of 36. Due to the dependence of CRS on FRS, CRS was converted to a percentage by dividing by the number of items missed on the free recall portion (i.e., 36 minus FRS). A lower score indicated worse memory performance. Thirteen participants were missing mCRT data so they were excluded from analyses involving episodic memory scores.

### 2.5. Determination of clinical status

A panel of reviewers with expertise in the assessment of adults with DS assigned a consensus diagnosis to each participant based on their neuropsychological testing, clinical chart reviews, interviews with knowledgeable informants, health history, functional and vocational abilities, and neuropsychiatric symptoms. Results from the mCRT, neuroimaging, and other biomarkers were not considered during the consensus case conference (35). Consensus diagnoses followed the criteria outlined in the International Classification of Diseases, 10^th^ Revision, and the Diagnostic and Statistical Manual of Mental Disorders, 4^th^ Edition, Text Revision, as previously described (36). Participants were given one of the following diagnoses: a) cognitively stable (CS), indicating no clinically significant decline beyond what would be expected with typical aging; b) mild cognitive impairment (MCI-DS), indicating mild cognitive and/or functional decline exceeding age-related expectations but insufficient to suggest dementia; c) dementia, indicating substantial decline of greater than six months; or d) unable to determine due to complications, indicating evidence of decline was observed, but confounding factors (e.g., medical conditions or major life events) prevented clear attribution to aging-associated neuropathology). Participants with a consensus diagnosis of MCI-DS or dementia were combined into a single cognitive impairment (CI) group for analysis.

### 2.6. Statistical analysis

All data analyses were conducted using R (version 4.3.3) and RStudio (version 2026.01.1+403) software. Differences in demographic variables between the two clinical status groups were tested using two-sample t-tests or chi-squared tests for continuous and categorical measures, respectively. Multiple linear regression was used to test clinical status group differences in regional brain volume measures as well as associations between volume measures and memory performance across groups. All models included age and sex as covariates. Reported results were considered significant at α < 0.05, after correcting for multiple comparisons at the level of the omnibus test using the Holm method. Regions that differed significantly between clinical status groups, along with age and sex, were included as predictors in a random forest model. Random forest classification was performed using 1000 bootstrap samples and leave-one-out cross validation to test which combination of predictors best classified clinical status. Bootstrapped receiver operating characteristic (ROC) curves were generated, and area under the curve (AUC) was calculated. The DeLong test was used to test for differences in model AUCs (37).

## 3. RESULTS

### 3.1. Participant demographics

A total sample of 274 participants from data freeze 5 had a T1-weighted image available from their baseline imaging visit acquired using the harmonized ABC-DS protocol. Four participants had a diagnosis that was unable to be determined, 30 participants had scans that did not pass visual quality control procedures, and seven participants had an eTIV that was greater than three mean absolute deviations above or below the mean. Additionally, there was one site that had only one participant, so this participant was excluded from ComBat harmonization. These 42 participants were excluded from the final sample, which consisted of 232 participants. The mean number of participants in each of the eight remaining study sites was 29 (range: 16-48), in line with the recommendation of 20-30 participants per batch (29). Demographic information for this primary sample is summarized in **Table 1**. The CI group consisted of 20 participants with MCI-DS and 10 participants with dementia. The CS group was younger than the CI group (*t* = - 10.841, *p* < 0.001). The two groups did not differ by sex (*χ*^2^ = 0.261, *p* = 0.609). Age was significantly associated with volume in all but five brain regions (Supplementary Table S1).

**Table 1.** Sample demographic characteristics.

| Site | All sites | Site 1 | Site 2 | Site 3 | Site 4 | Site 5 | Site 6 | Site 7 | Site 8 |
|---|---|---|---|---|---|---|---|---|---|
| Cognitively stable |  |  |  |  |  |  |  |  |  |
| n | 202 | 17 | 17 | 30 | 24 | 34 | 16 | 22 | 42 |
| Age, mean (SD) | 40.0 (8.27) | 38 (6.9) | 43.5 (8.0) | 43.7 (9.5) | 41.6 (11.3) | 38.0 (7.4) | 40.7 (7.6) | 40.2 (6.3) | 37.0 (6.3) |
| Female, n (%) | 95 (47.0%) | 8 (47.1%) | 11 (64.7%) | 11 (36.7%) | 9 (37.5%) | 11 (32.4%) | 4 (25.0%) | 10 (45.5%) | 20 (47.6%) |
| Race/ethnicity, n (%) |  |  |  |  |  |  |  |  |  |
| White non-Hispanic | 183 (92.4%) | 15 (88.2%) | 14 (82.4%) | 23 (76.7%) | 22 (91.7%) | 33 (97.1%) | 14 (87.5%) | 22 (100.0%) | 40 (95.2%) |
| Black non-Hispanic | 3 (1.5%) | 0 (0%) | 1 (5.9%) | 0 (0%) | 1 (4.2%) | 0 (0%) | 1 (6.3%) | 0 (0%) | 0 (0%) |
| American Indian/Native | 0 (0%) | 0 (0%) | 0 (0%) | 0 (0%) | 0 (0%) | 0 (0%) | 0 (0%) | 0 (0%) | 0 (0%) |
| Asian/Asian British | 1 (0.5%) | 1 (5.9%) | 0 (0%) | 0 (0%) | 0 (0%) | 0 (0%) | 0 (0%) | 0 (0%) | 0 (0%) |
| Hispanic | 11 (5.4%) | 1 (5.9%) | 2 (11.8%) | 6 (20.0%) | 1 (4.2%) | 0 (0%) | 0 (0%) | 0 (0%) | 1 (2.4%) |
| Other/missing | 4 (2.0%) | 0 (0%) | 0 (0%) | 1 (3.3%) | 0 (0%) | 1 (2.9%) | 1 (6.3%) | 0 (0%) | 1 (2.4%) |
| Intellectual disability, n (%) |  |  |  |  |  |  |  |  |  |
| Mild | 91 (45.0%) | 8 (47.1%) | 9 (52.9%) | 14 (46.7%) | 13 (54.2%) | 15 (44.1%) | 7 (43.8%) | 5 (22.7%) | 20 (47.6%) |
| Moderate | 99 (49.0%) | 8 (47.1%) | 8 (47.1%) | 16 (53.3%) | 11 (45.8%) | 18 (52.9%) | 9 (56.2%) | 16 (72.7 %) | 13 (31.0%) |
| Severe | 11 (5.4%) | 1 (5.9%) | 0 (0%) | 0 (0%) | 0 (0%) | 1 (2.9%) | 0 (0%) | 1 (4.6%) | 8 (19.0%) |
| Missing | 1 (0.5%) | 0 (0%) | 0 (0%) | 0 (0%) | 0 (0%) | 0 (0%) | 0 (0%) | 0 (0%) | 1 (2.4%) |
| APOE, n (%) |  |  |  |  |  |  |  |  |  |
| e4+ | 44 (21.8%) | 4 (23.5%) | 3 (17.6%) | 5 (16.7%) | 5 (20.8%) | 7 (20.6%) | 2 (12.5%) | 8 (36.4%) | 10 (23.8%) |
| e4- | 132 (65.3%) | 11 (64.7%) | 14 (82.4%) | 18 (60.0%) | 16 (66.7%) | 24 (70.6%) | 7 (43.8%) | 14 (63.6%) | 28 (66.7%) |
| Missing | 26 (12.9%) | 2 (11.8%) | 0 (0%) | 7 (23.3%) | 3 (12.5%) | 3 (8.8%) | 7 (43.8%) | 0 (0%) | 4 (9.5%) |
| Cognitive impairment |  |  |  |  |  |  |  |  |  |
| n | 30 | 2 | 3 | 7 | 6 | 4 | 0 | 2 | 6 |
| Age, mean (SD) | 53.1 (5.8) | 57 (2.8) | 56.7 (6.1) | 54.3 (6.9) | 52.3 (3.4) | 52 (3.7) | — | 51.5 (10.6) | 50.7 (7.3) |
| Female, n (%) | 11 (36.7%) | 1 (50.0%) | 2 (66.7%) | 1 (14.3%) | 1 (16.7%) | 1 (25.0%) | 0 (0%) | 2 (100%) | 3 (50.0%) |
| Race/ethnicity, n (%) |  |  |  |  |  |  |  |  |  |
| White non-Hispanic | 27 (90.0%) | 2 (100.0%) | 3 (100.0%) | 5 (71.4%) | 5 (83.3%) | 4 (100.0%) | 0 (0%) | 2 (100.0%) | 6 (100.0%) |
| Black non-Hispanic | 1 (3.3%) | 0 (0%) | 0 (0%) | 0 (0%) | 1 (16.7%) | 0 (0%) | 0 (0%) | 0 (0%) | 0 (0%) |
| American Indian/Native | 0 (0%) | 0 (0%) | 0 (0%) | 0 (0%) | 0 (0%) | 0 (0%) | 0 (0%) | 0 (0%) | 0 (0%) |
| Asian/Asian British | 0 (0%) | 0 (0%) | 0 (0%) | 0 (0%) | 0 (0%) | 0 (0%) | 0 (0%) | 0 (0%) | 0 (0%) |
| Hispanic | 2 (6.7%) | 0 (0%) | 0 (0%) | 2 (28.6%) | 0 (0%) | 0 (0%) | 0 (0%) | 0 (0%) | 0 (0%) |
| Other/missing | 0 (0%) | 0 (0%) | 0 (0%) | 0 (0%) | 0 (0%) | 0 (0%) | 0 (0%) | 0 (0%) | 0 (0%) |
| Intellectual disability, n (%) |  |  |  |  |  |  |  |  |  |
| Mild | 10 (33.3%) | 0 (0%) | 1 (33.3%) | 3 (42.9.0%) | 2 (33.3%) | 1 (25.0%) | 0 (0%) | 0 (0%) | 3 (50.0%) |
| Moderate | 15 (50.0%) | 1 (50.0%) | 2 (66.7%) | 3 (42.9.0%) | 3 (50.0%) | 2 (50.0%) | 0 (0%) | 2 (100.0%) | 2 (33.3%) |
| Severe | 3 (10.0%) | 1 (50.0%) | 0 (0%) | 0 (0%) | 0 (0%) | 1 (25.0%) | 0 (0%) | 0 (0%) | 1 (16.7%) |
| Missing | 2 (6.7%) | 0 (0%) | 0 (0%) | 1 (14.3%) | 1 (16.7%) | 0 (0%) | 0 (0%) | 0 (0%) | 0 (0%) |
| APOE, n (%) |  |  |  |  |  |  |  |  |  |
| e4+ | 5 (16.7%) | 0 (0%) | 0 (0%) | 1 (14.3%) | 2 (33.3%) | 0 (0%) | 0 (0%) | 0 (0%) | 2 (33.3%) |
| e4- | 21 (70.0%) | 1 (50.0%) | 2 (66.7%) | 6 (85.7%) | 4 (66.7%) | 3 (75.0%) | 0 (0%) | 2 (100.0%) | 3 (50.0%) |
| Missing | 4 (13.3%) | 1 (50.0%) | 1 (33.3%) | 0 (0%) | 0 (0%) | 1 (25.0%) | 0 (0%) | 0 (0%) | 1 (16.7%) |

Older age was associated with lower volume in all of these regions except choroid plexus, which exhibited greater volume in older age. There were sex differences in volume for ten regions: parahippocampal cortex, caudate, ventral diencephalon, medial orbitofrontal cortex, caudal anterior cingulate cortex, hippocampus, superior temporal cortex, temporal pole, pars orbitalis, and posterior cingulate cortex (Supplementary Table S2). Female participants had greater volume in these regions compared to male participants. There were no differences in volume related to APOE e4 carrier status (Supplementary Table S3).

### 3.2. Clinical status group differences in regional brain volumes

The CI group had significantly smaller volumes across 14 subcortical, temporal, parietal, and frontal ROIs relative to the CS group (all *β* ≤ -0.150 and *p* ≤ 0.030; Figure 1A-N and P; Supplementary Table S4). These included middle temporal gyrus, amygdala, lateral occipital cortex, fusiform gyrus, nucleus accumbens, hippocampus, inferior temporal gyrus, rostral middle frontal gyrus, putamen, inferior parietal cortex, caudal middle frontal gyrus, superior frontal gyrus, superior parietal cortex, and precuneus. Additionally, the CI group had significantly larger choroid plexus volume compared to the CS group (*β* = 0.172 and *p* = 0.020; Figure 1O-P; Supplementary Table S4).

**Figure 1.**
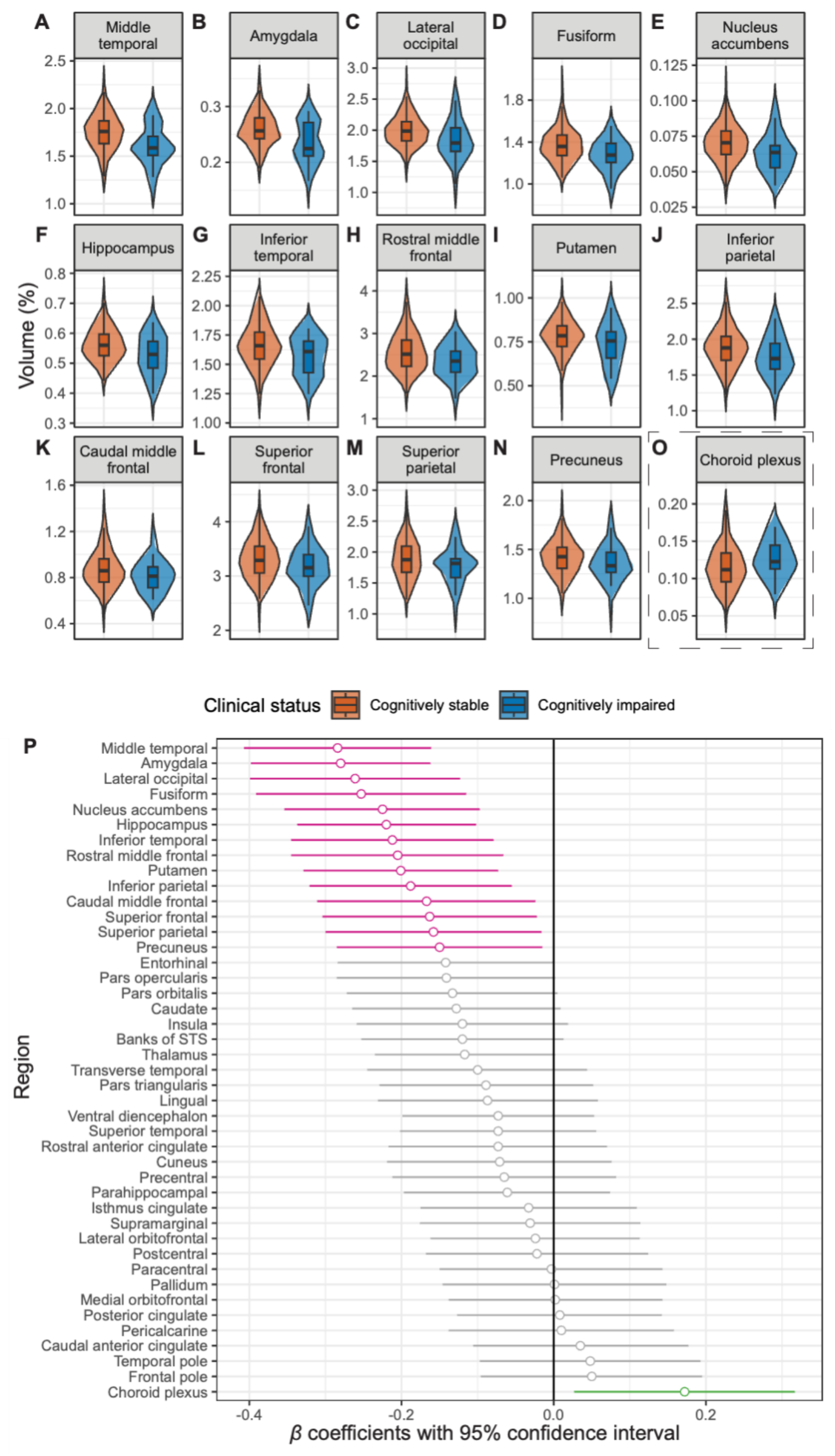
Significant relationships between clinical status and normalized ROI volumes after adjusting for age and sex. (A-N) CI group had lower volume in key subcortical and cortical ROIs. (O) CI group had greater choroid plexus volume. Dashed line added to highlight the only region that was larger in the CI group. (P) Effect sizes of ROI volume differences between clinical status groups. Positive beta coefficients, colored in pink, indicate greater volume in the CI group vs. the CS group. Negative beta coefficients, colored in green, indicate greater volume in the CS group vs. the CI group. CI = cognitive impairment, CS = cognitively stable, ROI = region of interest, STS = superior temporal sulcus.

### 3.3. Amygdala volume, middle temporal gyrus volume, and age optimize clinical status classification

The first random forest model included the 15 regional brain volumes that distinguished clinical status groups as well as age and sex covariates. This model performed well at distinguishing the CS group from the CI group (AUC = 0.85; Figure 2A). The three most important features were amygdala volume, middle temporal gyrus volume, and age (Figure 2B). A second model that included only these three features also performed well at differentiating the CS group from the CI group (AUC = 0.87; Figure 2C). The three features remained in the same rank order of importance (Figure 2D). There was no difference between the model AUCs (*D* = -0.332, *p* = 0.740). A third model with only two features, amygdala and middle temporal gyrus volumes, also performed well (AUC = 0.83; Figure S1A-B), and there was no difference between the AUCs of models 2 and 3 (*D* = 0.812, *p* = 0.417).

**Figure 2.**
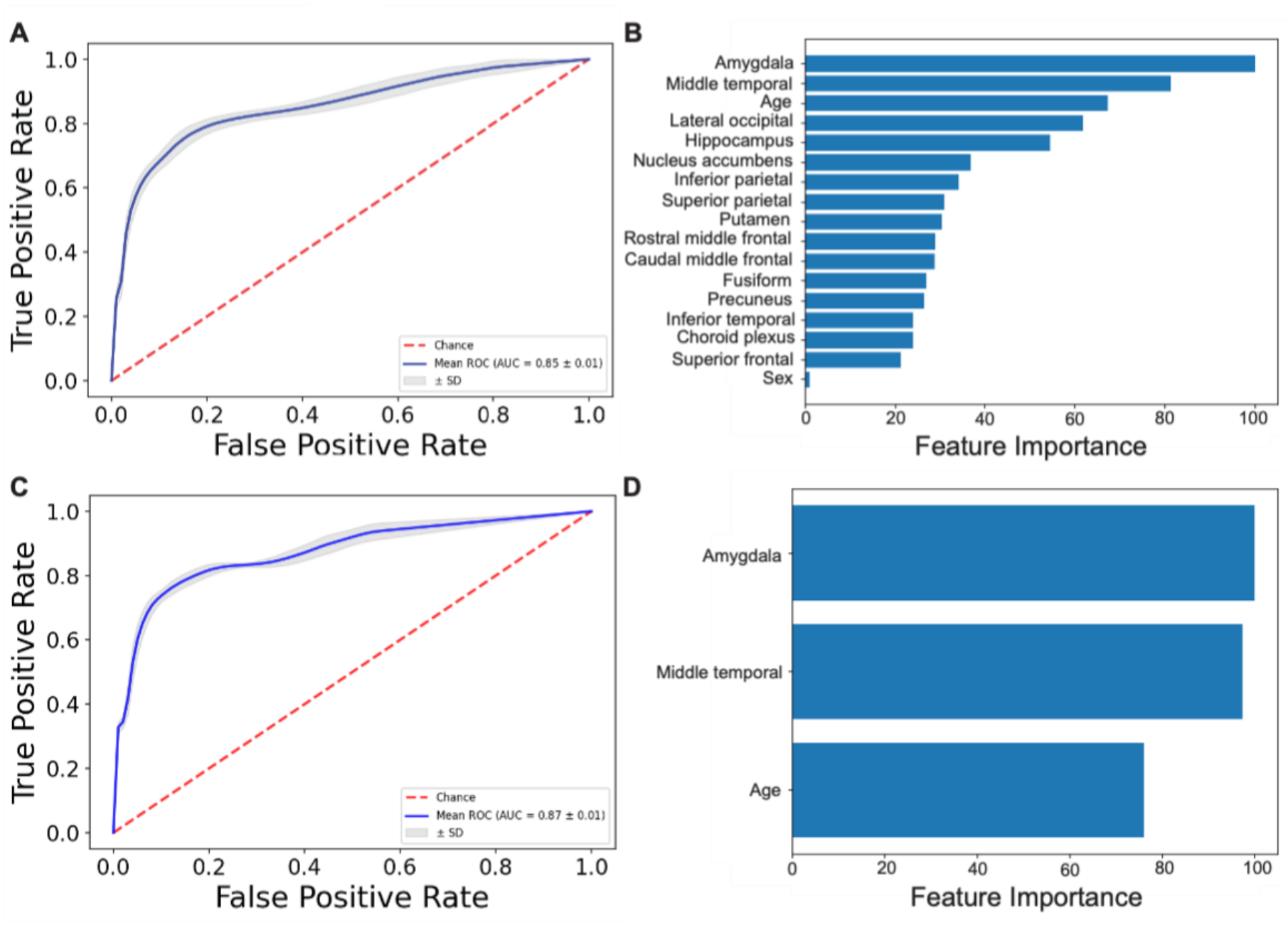
Random forest classification of clinical status. (A) Bootstrapped ROC curve for the first model containing 15 normalized ROI volumes that significantly differed between the CS and CI groups as well as age and sex. (B) Gini feature importance for the first model indicated that the top three features were amygdala, middle temporal gyrus, and age. (C) Bootstrapped ROC curve for the second model containing the three most important features from the first model. (D) Gini feature importance for the second model indicated that the three features remained in the same rank order of importance. AUC = area under the curve, CI = cognitive impairment, CS = cognitively stable, ROC = receiver operating characteristic, ROI = region of interest, SD = standard deviation.

### 3.4. Clinical status moderates relationship between volume and global cognition

Across both clinical status groups, lower inferior temporal gyrus volume was associated with lower DSMSE score, though the relationship was stronger within the CI group (CS: *β* = 0.182 and *p* = 0.006; CI: *β* = 0.575 and *p* = 0.001; Figure 3A; Supplementary Table S5). Additionally, within the CS group, lower volume in amygdala and fusiform gyrus and greater volume in paracentral gyrus was associated with lower DSMSE score (all |*β*| ≥ 0.133 and *p* ≤ 0.016; Figure 3B-D; Supplementary Table S5). In contrast, within the CI group, lower volume in superior frontal gyrus, caudal anterior cingulate cortex, entorhinal cortex, insula, and precuneus was associated with lower DSMSE score (all *β* ≥ 0.335 and *p* ≤ 0.035; Figure 3E-I; Supplementary Table S5).

**Figure 3.**
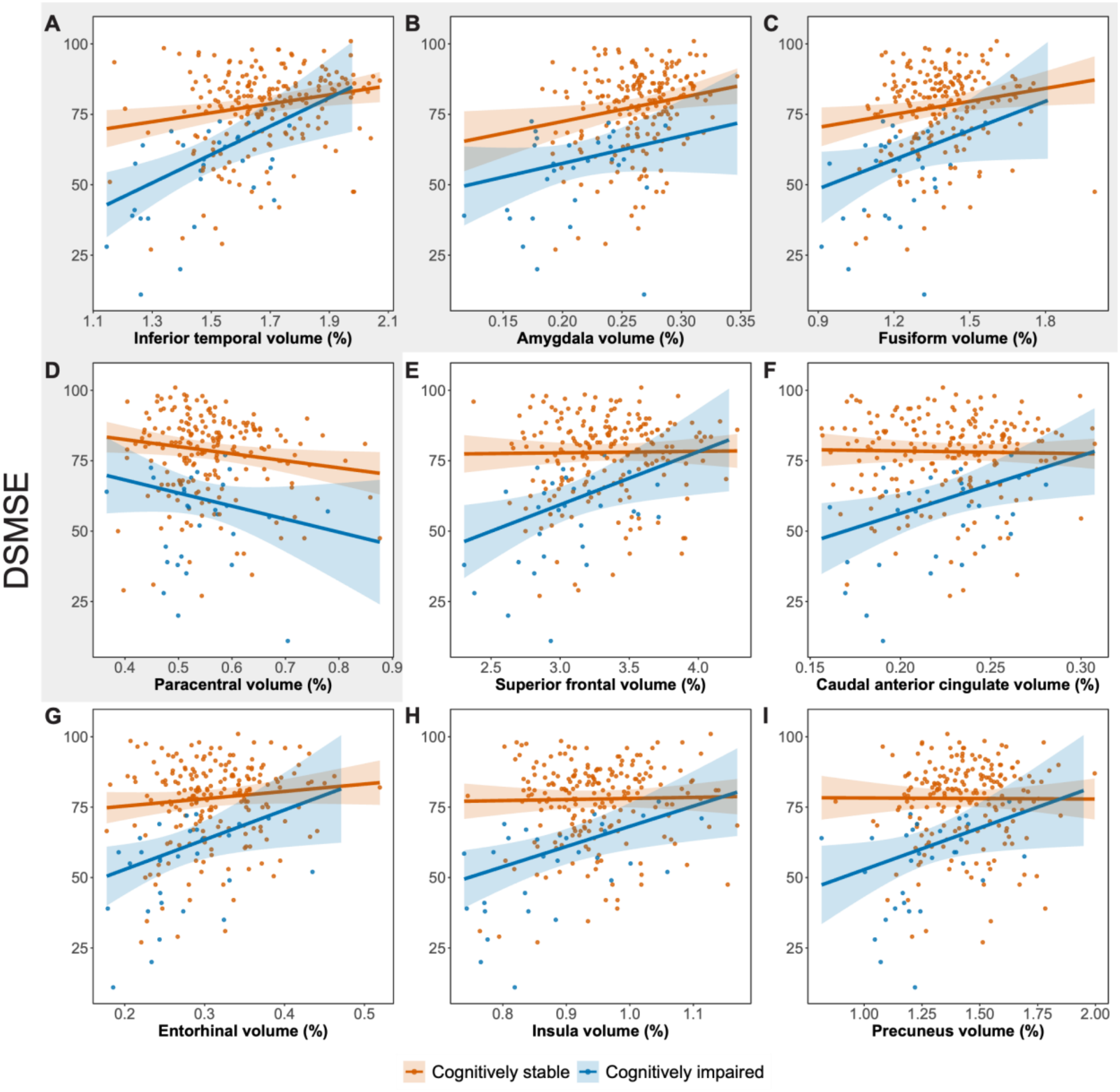
Significant relationships between normalized ROI volumes and DSMSE. Linear regression estimates, with 95% confidence intervals, are adjusted for age (held at mean-centered age) and sex (held at female), while data points represent unadjusted values. (A) Both CS and CI groups exhibited a positive association between inferior temporal gyrus volume and DSMSE. (B-D) In the CS group only, amygdala and fusiform gyrus volume was positively associated with DSMSE, while paracentral gyrus volume was negatively associated with DSMSE. Gray shaded box added to highlight effects within the CS group. (E-I) In the CI group only, there was a positive association between several cortical ROIs and DSMSE. CI = cognitive impairment, CS = cognitively stable, DSMSE = Down Syndrome Mental Status Exam, ROI = region of interest.

### 3.5. Clinical status moderates relationship between volume and episodic memory

Across both clinical status groups, lower volume in entorhinal cortex, inferior temporal gyrus, and amygdala was associated with lower TRS, though the relationship for entorhinal cortex and inferior temporal gyrus was steeper within the CI group (CS: all *β* ≥ 0.172 and *p* ≤ 0.025; CI: all *β* ≥ 0.454 and *p* ≤ 0.008; Figure 4A-C; Supplementary Table S6). Additionally, within the CS group, lower lateral occipital cortex volume was associated with lower TRS (*β* = 0.146 and *p* = 0.036; Figure 4D; Supplementary Table S6). In contrast, within the CI group, lower volume in fusiform gyrus, superior temporal gyrus, caudate, temporal pole, middle temporal gyrus, hippocampus, lateral orbitofrontal cortex, and medial orbitofrontal cortex, as well as greater volume in caudal middle frontal gyrus, was associated with lower TRS (all |*β*| ≥ 0.133 and *p* ≤ 0.016; Figure 4E-M; Supplementary Table S6).

**Figure 4.**
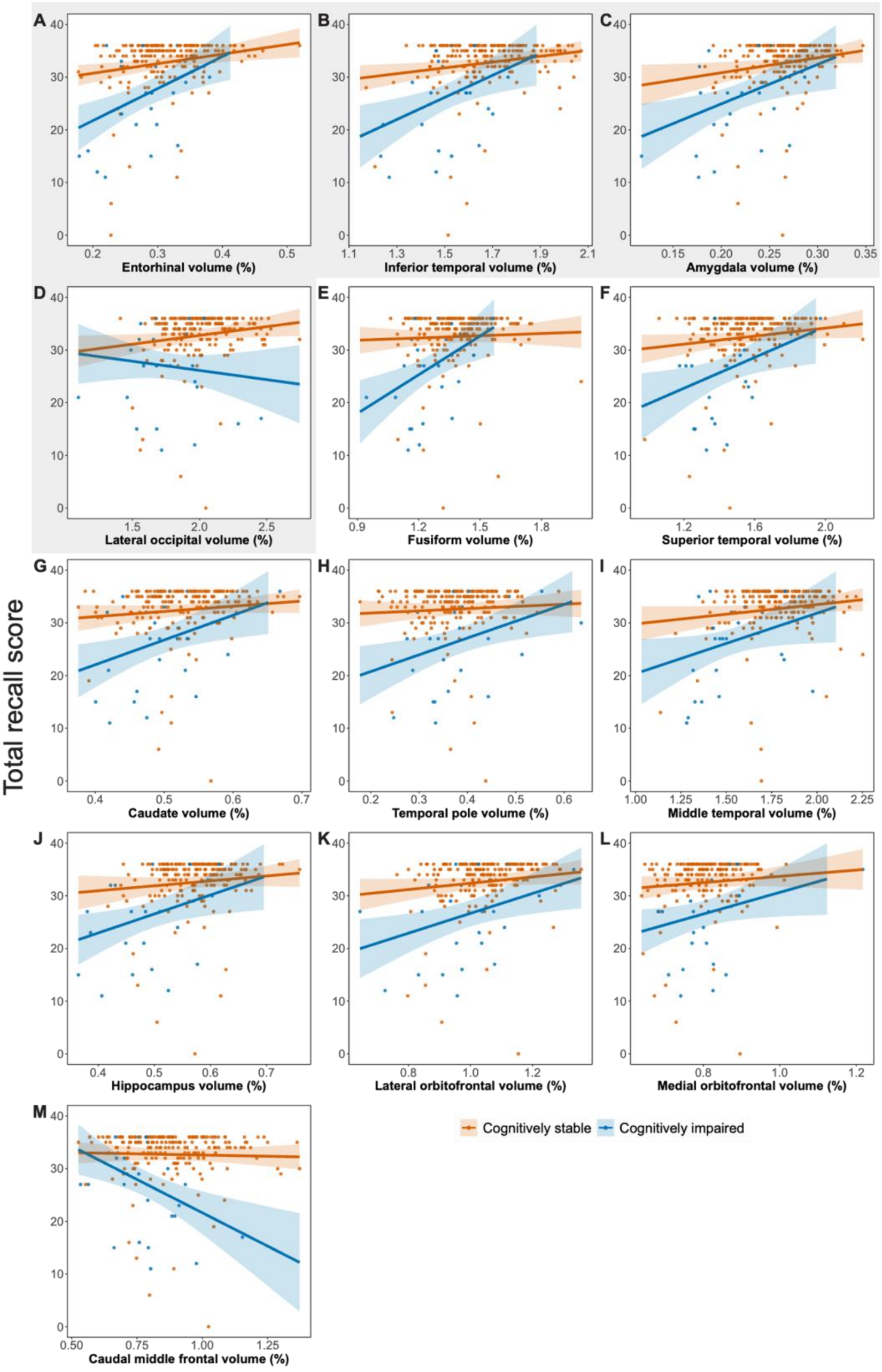
Significant relationships between normalized ROI volumes and TRS. Linear regression estimates, with 95% confidence intervals, are adjusted for age (held at mean-centered age) and sex (held at female), while data points represent unadjusted values. (A-C) Both CS and CI groups exhibited a positive association between entorhinal cortex, inferior temporal gyrus, and amygdala volume and TRS. (D) In the CS group only, lateral occipital cortex volume was positively associated with TRS. Gray shaded box added to highlight effects within the CS group. (E-M) In the CI group only, there was a positive association between several cortical and subcortical ROIs and TRS, as well as a negative association between caudal middle frontal gyrus volume and TRS. CI = cognitive impairment, CS = cognitively stable, ROI = region of interest, TRS = total recall score.

Within the CS group, lower volume in amygdala, inferior temporal gyrus, and entorhinal cortex and greater volume in paracentral gyrus was associated with lower FRS (all |*β*| ≥ 0.131 and *p* ≤ 0.048; Supplementary Figure S2A-D; Supplementary Table S7). However, within the CI group, lower volume in the temporal pole and medial orbitofrontal cortex was associated with lower FRS (all *β* ≥ 0.319 and *p* = 0.034; Supplementary Figure S2E-F; Supplementary Table S7). There were no significant interaction effects of clinical status on the relationship between volume and FRS.

Across both clinical status groups, lower volume in entorhinal cortex was associated with lower CRS percentage (CS: *β* = 0.174 and *p* = 0.008; CI: *β* = 0.490 and *p* = 0.007; Supplementary Figure S3A; Supplementary Table S8). Within the CS group, lower volume in lateral occipital cortex and caudal anterior cingulate cortex was associated with lower CRS percentage (all *β* ≥ 0.141 and *p* = 0.037; Supplementary Figure S3B-C; Supplementary Table S8). In contrast, within the CI group, lower volume in fusiform gyrus, inferior temporal gyrus, superior temporal gyrus, caudate, and lateral orbitofrontal cortex, as well as greater volume in caudal middle frontal gyrus, was associated with lower CRS percentage (all |*β*| ≥ 0.323 and *p* ≤ 0.034; Supplementary Figure S3D-I; Supplementary Table S8).

## 4. DISCUSSION

We found that individuals with cognitive impairment had lower volumes across multiple cortical and subcortical regions and greater choroid plexus volume than their cognitively stable peers. Older age was associated with lower volume across most brain regions. Female participants had greater volume in select regions after correcting for intracranial volume. There were no differences in volume between APOE e4 carriers and non-carriers. Amygdala and middle temporal gyrus volumes, along with age, were the strongest features for classifying clinical status. Positive associations with global cognition were confined to temporal regions in cognitively stable individuals and extended to frontal, parietal, and limbic regions in individuals with cognitive impairment. Memory associations involved temporal and additional regions in both groups. These findings persisted after adjusting for age, indicating that chronological age alone did not account for the observed group differences and cognitive associations.

The cognitive impairment group exhibited relatively greater atrophy in several subcortical regions, particularly the amygdala, hippocampus, and putamen, as well as lateral temporal, lateral occipital, and lateral and medial parietal cortical areas, consistent with previous reports in DS (7,18,19,38) as well as sporadic AD (15,16) and autosomal dominant AD (ADAD) (8,9,39). Broadly speaking, AD-related neurodegeneration in individuals with DS appears to affect the same cortical and subcortical structures that are vulnerable to atrophy in both sporadic AD and ADAD. However, individuals with DS have smaller initial brain volumes in the hippocampus and amygdala, and volume loss begins up to two decades before symptom onset, reflecting an accelerated aging phenotype (7,9). Lateral and superior frontal cortex, fusiform gyrus, and nucleus accumbens were also smaller in individuals with cognitive impairment, though clinical AD progression-related atrophy in these regions has not been widely reported in DS. Typically medial and inferior frontal cortex are cited as AD signature regions (18). However, greater amyloid binding in superior and middle frontal gyri has been observed in MCI-DS (40), suggesting that frontal areas outside the prefrontal cortex may also be vulnerable to AD pathology-mediated neurodegeneration as the disease progresses. Additionally, fusiform gyrus cortical thinning was linked to increased tau accumulation in a small sample of adults with DS that included individuals with cognitive impairment (41), underscoring the importance of including the fusiform gyrus as an AD signature region in DS. A recent study found smaller nucleus accumbens volume in amyloid positive cognitively stable individuals with DS (8). The striatum is the earliest region to accumulate amyloid in DS and ADAD (42), which may explain the neurodegeneration observed in multiple striatal structures consistent with previous reports in both genetic forms of AD (7,16). Our study draws from an overlapping sample within the same consortium, however we utilized an updated image processing methodology. By demonstrating that these volume reductions persist in our CI group, we extend these initial presymptomatic observations to suggest progressive subcortical neurodegeneration beyond the amygdala, hippocampus, and putamen across the entire AD-DS clinical spectrum.

Entorhinal cortex volume was smaller in individuals with cognitive impairment but did not differ significantly after multiple comparison correction. Nevertheless, it was associated with both TRS and CRS in both groups. A bilateral ROI may obscure localized effects, as our previous work identified the greatest AD-related neurodegeneration in the left anterolateral entorhinal cortex (11). These findings highlight cognitive associations despite the absence of a significant group difference.

Enlarged choroid plexus volume has been observed in Alzheimer’s disease as well as other neurodegenerative conditions such as Parkinson’s disease, multiple sclerosis, and amyotrophic lateral sclerosis (20,43–45). However, we believe the present study is among the first to report larger choroid plexus volume among individuals with DS who have cognitive impairment. The choroid plexus is a collection of epithelial cells and capillaries that forms the blood-cerebrospinal fluid (CSF) barrier. The primary functions of the choroid plexus are CSF production, waste removal, and immune surveillance (46). In DS, aging and AD pathology undermine choroid plexus structure and function through several mechanistic pathways (47). Although amyloid overproduction is considered to be the primary driver of AD pathogenesis in DS, neuroinflammation, immune dysregulation, and cerebrovascular dysfunction may also exacerbate pathology accumulation by disrupting clearance mechanisms (21). Chronic systemic inflammation (48) and microglial dysfunction (21,49) slow the breakdown and clearance of amyloid from fibrillar plaques. Neuroinflammation contributes to fibrosis and dystrophic calcification of the stroma as well as blood vessel thickening (21,50). These changes may alter the morphology of the choroid plexus, including enlargement of the basement membrane (20) and stromal cell proliferation (47), which leads to impaired waste clearance and increased immune cell infiltration (51). Additionally, cerebral amyloid angiopathy and enlarged perivascular spaces, both of which are commonly found in older adults with DS, are indicators of vascular endothelial dysfunction (52), which may compromise blood-CSF barrier integrity and reduce waste clearance via the choroid plexus. Future work should incorporate advanced deep learning segmentation approaches to extract morphological features within the choroid plexus in people with DS and investigate their relationship with AD pathology and clinical progression.

Though over a dozen brain regions differed in volume between the clinical status groups, amygdala and middle temporal gyrus emerged as the best classifiers of cognitive impairment. Age was also a top feature in the random forest classification, which was not surprising given that age is a primary risk factor for AD in DS, reflected in the older age of the cognitive impairment group. However, removing age did not significantly alter model performance, suggesting that the explanatory power of age was captured, at least in part, by the volume features. Amygdala volume was associated with global cognition in the cognitively stable group as well as episodic memory in both groups, while middle temporal gyrus volume was associated with episodic memory in the cognitive impairment group. Together, these findings highlight the critical role of neurodegeneration within the amygdala and temporal cortex in tracking the clinical progression of AD in DS.

Within the cognitively stable group, global cognition, as measured by the DSMSE, was positively correlated with amygdala, fusiform gyrus, and inferior temporal gyrus volumes. Since memory is one of the earliest and most sensitive cognitive domains to show decline in preclinical AD-DS (53), the memory component of the DSMSE may have a disproportionate influence on the overall score in cognitively stable participants. Consequently, the brain regions that correlate with DSMSE are limited to memory-supporting areas of the temporal lobe in these individuals. Within participants with cognitive impairment, global cognition was positively associated with volumes across the frontal, parietal, and limbic cortices, likely reflecting decline in additional cognitive functions such as language, visuomotor, and visuospatial abilities that rely on higher-order cortical areas.

As expected, episodic memory was positively associated with regional volumes within the temporal lobe regardless of clinical status. However, additional occipital and frontal cortical volumes also tracked with memory performance in both groups. Evidence for the presence of a relationship between cortical neurodegeneration beyond the temporal lobe and memory performance in asymptomatic individuals with DS is mixed (19). Despite the medial temporal lobe’s outsized role in episodic memory, engagement of other cortical structures is crucial for accurate encoding and retrieval as they support visual processing, attention, and executive function (19,54). This may explain why atrophy in regions outside the temporal lobe was related to poorer memory in all participants regardless of clinical status. The relationships between regional brain volumes and TRS, which reflects the sum of FRS and CRS, capture nearly all of the unique associations for both FRS and CRS, indicating that TRS is a useful summary measure of episodic memory in this population, in agreement with prior studies (55). Many but not all of the regions that were positively associated with episodic memory also distinguished participants with cognitive impairment from their cognitively stable peers, highlighting the importance of timing when investigating the coupling between region-specific neurodegeneration and cognitive outcomes relevant to clinical progression in AD-DS.

The negative associations between paracentral gyrus volume and both DSMSE and FRS within the cognitively stable group and between caudal middle frontal gyrus volume and both CRS and TRS within the cognitive impairment group appear paradoxical within the framework of neurodegeneration-related cognitive decline. Localized inflammation, edema, glial recruitment, and cellular hypertrophy related to beta-amyloid deposition may contribute to an increase in MRI-derived brain volumetric measures (56–58). The paracentral and middle frontal gyri are among the earliest regions to accumulate amyloid plaques (59), though volumetric increases in these regions have not been widely reported in the context of AD. It is possible that AD-related increases in brain volume are transient and difficult to capture in cross-sectional group analysis. Alternatively these relationships may be the product of an image processing artifact due to the location of these regions near the superior midline of the brain proximal to the meninges. Low contrast between the cortex and meninges may have caused FreeSurfer to erroneously include non-brain tissue such as dura mater within the pial surface, resulting in an inflated volume estimate (60). However, it remains unclear why other neighboring regions would not be impacted in the same way or why the volumes of these regions are negatively related to cognitive performance.

Several limitations warrant consideration. The racial and ethnic makeup of the sample does not reflect the diversity of people with DS in the United States (61) and therefore limits the generalizability of our findings. Several initiatives are underway to increase participation of individuals from minoritized groups in the ABC-DS study (25). Combining participants with MCI-DS (n = 20) and dementia (n = 10) may obscure differences between clinical stages; larger samples should examine these groups separately and investigate how sex-specific interactions with clinical status, biological states such as menopause, and genetic risk factors may influence neurodegeneration signatures. The cross-sectional design precludes establishing the temporal sequence of volume and cognitive changes. Longitudinal studies should test whether regional volumes predict subsequent decline and whether trajectories differ between individuals who develop cognitive impairment and those who remain stable. Atypical neurodevelopment and age-related changes in frontal anatomy (16) also complicate interpretation, particularly of the negative volume-cognition associations in paracentral and caudal middle frontal gyri. Future work should assess additional indicators of early impairment such as executive function and behavioral and psychological symptoms of dementia that may depend on frontal gray matter integrity. Notably young adults with DS who do not have dementia exhibit several key differences in brain anatomy relative to age-matched neurotypical controls, including smaller hippocampus volume, with mixed findings of both larger and smaller volumes in temporal, parietal, prefrontal, and occipital cortices (10,16,18,38). Since most of these participants were under 40 years of age, these morphological differences are likely attributable to atypical development rather than age or AD pathology, the latter of which was the focus of the present study investigation. However, direct comparison of people with DS against age-matched typically-developing controls would more definitively differentiate anatomical effects due to neurodevelopment from those due to aging and AD.

In conclusion, these findings establish a regionally specific neuroanatomical framework for understanding the progression of Alzheimer’s disease in Down syndrome. The pattern that emerges, specifically limbic and temporal lobe atrophy accompanying early, pre-symptomatic changes in cognition, with broader frontal, parietal, and striatal involvement emerging as individuals become clinically impaired, mirrors the known staging of AD pathology and suggests that MRI-derived volumetric measures can serve as sensitive, non-invasive indicators of disease progression in this population. The robustness of amygdala and middle temporal gyrus as classifiers of clinical status date establishes their candidacy as structural biomarkers of AD-DS progression. While longitudinal data from ABC-DS continue to accumulate, the present cross-sectional characterization provides a critical reference for tracking the pattern of regional brain atrophy associated with cognitive impairment in DS, ultimately improving diagnosis and disease monitoring of one of the most at-risk populations for AD.

## Consent Statement

All research procedures were reviewed and approved by the institutional review boards of all collaborating institutions (University of Pittsburgh, University of Wisconsin–Madison, Washington University in St. Louis, University of Cambridge, Columbia University Irving Medical Center, Massachusetts General Hospital, University of California, Irvine, University of Kentucky, and University of Kansas) and were performed in accordance with the Declaration of Helsinki. Informed consent, as well as assent, was obtained from all participants and/or their legally authorized representatives.

## Acknowledgements

The authors are grateful to the ABC-DS study participants, their families and care providers, and the ABC-DS research and support staff for their contributions to this study. This manuscript has been reviewed by ABC-DS investigators for scientific content and consistency of data interpretation with previous ABC-DS study publications. The content is solely the responsibility of the authors and does not necessarily represent the official views of the NIH, the CPFT, the NIHR or the UK Department of Health and Social Care.

## Alzheimer’s Biomarker Consortium–Down Syndrome (ABC-DS) Investigators

Beau M. Ances, MD PhD; Howard F. Andrews, PhD; Karen Bell, MD; Adam M. Brickman, PhD; Stephanie Brown, PhD; Peter Bulova, MD; Jeff Burns, MD; Amrita Cheema, PhD; Bradley T. Christian, PhD; Isabel Clare, PhD; Ann D. Cohen, PhD; Eric W. Doran, MS; Tatiana M. Foroud, PhD; Benjamin L. Handen, PhD; Jordan Harp, PhD; Sigan L. Hartley, PhD; Elizabeth Head, PhD; Christy Hom, PhD; Milos D. Ikonomovic, MD; Sterling C Johnson, PhD; M. Ilyas Kamboh, PhD; David Keator, PhD; Julia K. Kofler, MD; Sharon J. Krinsky-McHale, PhD; Florence Lai, MD; Patrick Lao, PhD; Charles Laymon, PhD; Joseph Hyungwoo Lee, PhD; Ira T. Lott, MD; Mark Mapstone, PhD; Sid O’Bryant, PhD; Deborah Pang, MPH; Melissa Petersen, PhD; Julie C. Price, PhD; Lauren Ptomey, PhD; Margaret Pulsifer, PhD; Michael S. Rafii, MD PhD; Herminia Diana Rosas, MD; Carol Salas, PsyD; Frederick Schmitt, PhD; Nicole Schupf, PhD; Wayne P. Silverman, PhD; Dana L. Tudorascu, PhD; Badri Varadarajan, PhD; Michael A. Yassa, PhD; Shahid Zaman, MD PhD; Fan Zhang, PhD

