## Supplemental Material for "Regional brain atrophy as a neuroanatomical signature of Alzheimer’s disease progression in Down syndrome: A multi-site study"

#### Supplementary Methods

##### *Visual quality assessment*

The following bilateral ROIs were identified as being prone to FreeSurfer segmentation issues: superior frontal gyrus, rostral middle frontal gyrus, superior temporal gyrus, middle temporal gyrus, inferior temporal gyrus, temporal pole, lateral occipital cortex, hippocampus, and amygdala. 178 participants had at least one ROI volume that was in the top or bottom 5th percentile. Of these, 30 participants failed visual quality assessment. Visual assessment was performed using FreeView, the visual tool that comes with FreeSurfer software suite. Each flagged participant’s brainmask.mgz file, left and right hemisphere pial and white matter boundary surface files, and aparc+aseg.mgz file was systemically reviewed. All slices were visually inspected for over- or under-boundary estimations. Any regions exhibiting boundary exclusion were documented accordingly. If the exclusion was significant and considered to have the potential to compromise downstream analyses, the participant was flagged and excluded from analyses.

### Supplementary Tables

Supplementary Table S1. Relationships between age and ROI volume

| ROI outcome | $F$ | $F$ $p$-value | Holm-adj. $F$ $p$-value | $b$ | 95% CI for $b$ | $\beta$ | 95% CI for $\beta$ | $p$-value |
|---|---|---|---|---|---|---|---|---|
| Thalamus | 111.375 | <0.001 | <0.001 | -0.006 | (-0.008, -0.005) | -0.571 | (-0.678, -0.465) | <0.001 |
| Amygdala | 97.081 | <0.001 | <0.001 | -0.002 | (-0.003, -0.002) | -0.545 | (-0.654, -0.436) | <0.001 |
| Hippocampus | 88.698 | <0.001 | <0.001 | -0.004 | (-0.005, -0.003) | -0.528 | (-0.638, -0.417) | <0.001 |
| Middle temporal | 75.046 | <0.001 | <0.001 | -0.012 | (-0.015, -0.009) | -0.496 | (-0.609, -0.383) | <0.001 |
| Ventral diencephalon | 63.329 | <0.001 | <0.001 | -0.003 | (-0.003, -0.002) | -0.465 | (-0.580, -0.350) | <0.001 |
| Nucleus accumbens | 58.709 | <0.001 | <0.001 | -0.001 | (-0.001, -0.001) | -0.451 | (-0.567, -0.335) | <0.001 |
| Putamen | 57.524 | <0.001 | <0.001 | -0.005 | (-0.007, -0.004) | -0.447 | (-0.563, -0.331) | <0.001 |
| Banks of superior temporal sulcus | 54.556 | <0.001 | <0.001 | -0.002 | (-0.003, -0.002) | -0.438 | (-0.555, -0.321) | <0.001 |
| Superior temporal | 54.541 | <0.001 | <0.001 | -0.010 | (-0.012, -0.007) | -0.438 | (-0.555, -0.321) | <0.001 |
| Inferior parietal | 50.107 | <0.001 | <0.001 | -0.013 | (-0.017, -0.010) | -0.423 | (-0.541, -0.305) | <0.001 |
| Inferior temporal | 47.719 | <0.001 | <0.001 | -0.009 | (-0.011, -0.006) | -0.415 | (-0.533, -0.296) | <0.001 |
| Precuneus | 43.624 | <0.001 | <0.001 | -0.008 | (-0.011, -0.006) | -0.399 | (-0.518, -0.280) | <0.001 |
| Posterior cingulate | 39.069 | <0.001 | <0.001 | -0.002 | (-0.003, -0.001) | -0.381 | (-0.501, -0.261) | <0.001 |
| Lateral orbitofrontal | 34.877 | <0.001 | <0.001 | -0.005 | (-0.006, -0.003) | -0.363 | (-0.484, -0.242) | <0.001 |
| Insula | 25.688 | <0.001 | <0.001 | -0.003 | (-0.004, -0.002) | -0.317 | (-0.440, -0.194) | <0.001 |
| Pars triangularis | 24.377 | <0.001 | <0.001 | -0.004 | (-0.006, -0.003) | -0.310 | (-0.433, -0.186) | <0.001 |
| Lateral occipital | 23.240 | <0.001 | <0.001 | -0.009 | (-0.012, -0.005) | -0.303 | (-0.427, -0.179) | <0.001 |
| Rostral middle frontal | 21.697 | <0.001 | <0.001 | -0.015 | (-0.021, -0.009) | -0.294 | (-0.418, -0.169) | <0.001 |
| Fusiform | 20.677 | <0.001 | <0.001 | -0.005 | (-0.007, -0.003) | -0.287 | (-0.412, -0.163) | <0.001 |
| Pars orbitalis | 19.232 | <0.001 | <0.001 | -0.002 | (-0.002, -0.001) | -0.278 | (-0.403, -0.153) | <0.001 |

| | | | | | | | | |
|---|---|---|---|---|---|---|---|---|
| Isthmus cingulate | 18.899 | <0.001 | <0.001 | -0.001 | (-0.002, -0.001) | -0.276 | (-0.400, -0.151) | <0.001 |
| Entorhinal | 18.529 | <0.001 | 0.001 | -0.002 | (-0.003, -0.001) | -0.273 | (-0.398, -0.148) | <0.001 |
| Superior frontal | 18.238 | <0.001 | 0.001 | -0.011 | (-0.016, -0.006) | -0.271 | (-0.396, -0.146) | <0.001 |
| Superior parietal | 16.676 | <0.001 | 0.001 | -0.009 | (-0.013, -0.005) | -0.26 | (-0.385, -0.135) | <0.001 |
| Rostral anterior cingulate | 16.295 | <0.001 | 0.001 | -0.001 | (-0.002, -0.001) | -0.257 | (-0.383, -0.132) | <0.001 |
| Parahippocampal | 15.730 | <0.001 | 0.002 | -0.001 | (-0.002, -0.001) | -0.253 | (-0.379, -0.127) | <0.001 |
| Caudate | 12.760 | <0.001 | 0.007 | -0.002 | (-0.002, -0.001) | -0.229 | (-0.356, -0.103) | <0.001 |
| Lingual | 11.587 | 0.001 | 0.013 | -0.004 | (-0.006, -0.002) | -0.219 | (-0.346, -0.092) | 0.001 |
| Supramarginal | 11.559 | 0.001 | 0.013 | -0.006 | (-0.009, -0.002) | -0.219 | (-0.346, -0.092) | 0.001 |
| Pars opercularis | 10.955 | 0.001 | 0.015 | -0.004 | (-0.006, -0.001) | -0.213 | (-0.340, -0.086) | 0.001 |
| Caudal middle frontal | 10.486 | 0.001 | 0.018 | -0.004 | (-0.006, -0.001) | -0.209 | (-0.336, -0.082) | 0.001 |
| Postcentral | 9.346 | 0.002 | 0.030 | -0.004 | (-0.007, -0.002) | -0.198 | (-0.325, -0.070) | 0.002 |
| Medial orbitofrontal | 8.974 | 0.003 | 0.033 | -0.002 | (-0.003, -0.001) | -0.194 | (-0.321, -0.066) | 0.003 |
| Choroid plexus | 6.910 | 0.009 | 0.092 | 0.001 | (0, 0.001) | 0.171 | (0.043, 0.299) | 0.009 |
| Caudal anterior cingulate | 6.209 | 0.013 | 0.121 | -0.001 | (-0.001, 0) | -0.162 | (-0.290, -0.034) | 0.013 |
| Transverse temporal | 5.567 | 0.019 | 0.153 | 0 | (-0.001, 0) | -0.154 | (-0.282, -0.025) | 0.019 |
| Paracentral | 5.329 | 0.022 | 0.153 | -0.001 | (-0.003, 0) | -0.150 | (-0.279, -0.022) | 0.022 |
| Precentral | 4.838 | 0.029 | 0.173 | -0.004 | (-0.007, 0) | -0.144 | (-0.272, -0.015) | 0.029 |
| Cuneus | 3.725 | 0.055 | 0.274 | -0.001 | (-0.003, 0) | -0.126 | (-0.255, 0.003) | 0.055 |
| Pallidum | 3.100 | 0.080 | 0.318 | 0 | (-0.001, 0) | -0.115 | (-0.244, 0.014) | 0.080 |
| Frontal pole | 2.835 | 0.094 | 0.318 | 0 | (-0.001, 0) | -0.110 | (-0.239, 0.019) | 0.094 |
| Pericalcarine | 2.265 | 0.134 | 0.318 | -0.001 | (-0.002, 0) | -0.099 | (-0.228, 0.031) | 0.134 |
| Temporal pole | 1.393 | 0.239 | 0.318 | -0.001 | (-0.002, 0) | -0.078 | (-0.207, 0.052) | 0.239 |

CI = confidence interval, ROI = region of interest.

Supplementary Table S2. Relationships between sex and ROI volume

| **ROI outcome** | ***t*** | ***t p*-value** | **Holm-adj. *t p*-value** | **Cohen’s d** |
| --- | --- | --- | --- | --- |
| Parahippocampal | 5.390 | <0.001 | <0.001 | 0.714 |
| Caudate | 4.744 | <0.001 | <0.001 | 0.643 |
| Ventral diencephalon | 4.319 | <0.001 | 0.001 | 0.583 |
| Medial orbitofrontal | 4.402 | <0.001 | 0.001 | 0.578 |
| Caudal anterior cingulate | 4.220 | <0.001 | 0.001 | 0.564 |
| Hippocampus | 4.105 | <0.001 | 0.002 | 0.548 |
| Superior temporal | 3.801 | <0.001 | 0.007 | 0.506 |
| Temporal pole | 3.401 | 0.001 | 0.029 | 0.469 |
| Pars orbitalis | 3.505 | 0.001 | 0.020 | 0.463 |
| Posterior cingulate | 3.386 | 0.001 | 0.029 | 0.456 |
| Putamen | 2.948 | 0.004 | 0.115 | 0.396 |
| Thalamus | 2.970 | 0.003 | 0.110 | 0.394 |
| Frontal pole | 2.714 | 0.007 | 0.224 | 0.364 |
| Transverse temporal | 2.638 | 0.009 | 0.269 | 0.352 |
| Insula | 2.436 | 0.016 | 0.457 | 0.326 |
| Amygdala | 2.433 | 0.016 | 0.457 | 0.317 |
| Lateral orbitofrontal | 2.332 | 0.021 | 0.558 | 0.312 |
| Nucleus accumbens | 2.243 | 0.026 | 0.675 | 0.297 |
| Isthmus cingulate | 2.171 | 0.031 | 0.779 | 0.291 |
| Paracentral | 1.949 | 0.053 | 1 | 0.260 |

| | | | | |
|---|---|---|---|---|
| Superior frontal | 1.980 | 0.049 | 1 | 0.259 |
| Pars opercularis | 1.814 | 0.071 | 1 | 0.241 |
| Lingual | 1.786 | 0.076 | 1 | 0.240 |
| Fusiform | 1.714 | 0.088 | 1 | 0.226 |
| Pallidum | 1.602 | 0.111 | 1 | 0.214 |
| Pars triangularis | 1.546 | 0.124 | 1 | 0.205 |
| Middle temporal | 1.456 | 0.147 | 1 | 0.193 |
| Caudal middle frontal | 1.337 | 0.183 | 1 | 0.176 |
| Rostral middle frontal | 1.244 | 0.215 | 1 | 0.167 |
| Pericalcarine | 1.176 | 0.241 | 1 | 0.159 |
| Banks of superior temporal sulcus | 1.134 | 0.258 | 1 | 0.153 |
| Choroid plexus | 0.954 | 0.341 | 1 | 0.126 |
| Postcentral | 0.901 | 0.369 | 1 | 0.123 |
| Superior parietal | 0.911 | 0.363 | 1 | 0.120 |
| Precentral | 0.815 | 0.416 | 1 | 0.110 |
| Inferior parietal | 0.803 | 0.423 | 1 | 0.105 |
| Precuneus | 0.717 | 0.474 | 1 | 0.092 |
| Inferior temporal | 0.489 | 0.625 | 1 | 0.065 |
| Rostral anterior cingulate | 0.135 | 0.893 | 1 | 0.018 |
| Entorhinal | -0.135 | 0.893 | 1 | -0.018 |
| Supramarginal | -0.314 | 0.754 | 1 | -0.042 |
| Lateral occipital | -0.532 | 0.595 | 1 | -0.067 |
| Cuneus | -0.593 | 0.554 | 1 | -0.080 |

ROI = region of interest.

Supplementary Table S3. Relationships between APOE e4 carrier status and ROI volume

| **ROI outcome** | ***t*** | ***t p*-value** | **Holm-adj. *t p*-value** | **Cohen’s d** |
| --- | --- | --- | --- | --- |
| Supramarginal | -2.386 | 0.019 | 0.831 | -0.386 |
| Caudal middle frontal | -2.102 | 0.039 | 1 | -0.369 |
| Precentral | -1.928 | 0.058 | 1 | -0.336 |
| Superior frontal | -1.697 | 0.094 | 1 | -0.278 |
| Entorhinal | 1.891 | 0.061 | 1 | 0.275 |
| Thalamus | -1.456 | 0.149 | 1 | -0.246 |
| Superior parietal | -1.408 | 0.163 | 1 | -0.244 |
| Hippocampus | -1.373 | 0.174 | 1 | -0.243 |
| Transverse temporal | -1.558 | 0.123 | 1 | -0.241 |
| Precuneus | -1.428 | 0.157 | 1 | -0.24 |
| Choroid plexus | 1.494 | 0.139 | 1 | 0.240 |
| Cuneus | 1.487 | 0.141 | 1 | 0.239 |
| Isthmus cingulate | -1.375 | 0.173 | 1 | -0.221 |
| Posterior cingulate | -1.087 | 0.281 | 1 | -0.196 |
| Amygdala | -1.183 | 0.24 | 1 | -0.187 |
| Lingual | -1.151 | 0.253 | 1 | -0.178 |
| Postcentral | -0.993 | 0.324 | 1 | -0.176 |
| Inferior temporal | -1.088 | 0.28 | 1 | -0.173 |
| Putamen | -0.898 | 0.372 | 1 | -0.145 |
| Pallidum | -0.964 | 0.337 | 1 | -0.142 |

| | | | | |
|---|---|---|---|---|
| Fusiform | -0.785 | 0.435 | 1 | -0.141 |
| Caudate | -0.827 | 0.411 | 1 | -0.134 |
| Superior temporal | -0.785 | 0.435 | 1 | -0.130 |
| Accumbens | -0.754 | 0.453 | 1 | -0.122 |
| Paracentral | -0.666 | 0.508 | 1 | -0.111 |
| Middle temporal | -0.570 | 0.57 | 1 | -0.098 |
| Ventral diencephalon | -0.545 | 0.587 | 1 | -0.087 |
| Rostral middle frontal | -0.450 | 0.654 | 1 | -0.074 |
| Temporal pole | 0.402 | 0.689 | 1 | 0.069 |
| Medial orbitofrontal | -0.382 | 0.704 | 1 | -0.064 |
| Lateral orbitofrontal | -0.318 | 0.752 | 1 | -0.061 |
| Rostral anterior cingulate | -0.320 | 0.75 | 1 | -0.053 |
| Banks of superior temporal sulcus | -0.310 | 0.757 | 1 | -0.047 |
| Pars orbitalis | -0.151 | 0.88 | 1 | -0.027 |
| Pars triangularis | 0.152 | 0.88 | 1 | 0.026 |
| Inferior parietal | -0.152 | 0.88 | 1 | -0.025 |
| Insula | 0.141 | 0.888 | 1 | 0.024 |
| Lateral occipital | -0.129 | 0.898 | 1 | -0.018 |
| Frontal pole | 0.072 | 0.943 | 1 | 0.013 |
| Pericalcarine | 0.041 | 0.967 | 1 | 0.007 |
| Caudal anterior cingulate | -0.035 | 0.972 | 1 | -0.006 |
| Pars opercularis | 0.014 | 0.989 | 1 | 0.002 |
| Parahippocampal | 0.009 | 0.993 | 1 | 0.001 |

ROI = region of interest.

Supplementary Table S4. Relationships between clinical status and ROI volume

| ROI outcome | $F$ | $F$ $p$-value | Holm-adj. $F$ $p$-value | $b$ | 95% CI for $b$ | $\beta$ | 95% CI for $\beta$ | $p$-value |
|---|---|---|---|---|---|---|---|---|
| Middle temporal | 34.941 | <0.001 | <0.001 | -0.186 | (-0.266, -0.105) | -0.284 | (-0.407, -0.161) | <0.001 |
| Amygdala | 45.957 | <0.001 | <0.001 | -0.031 | (-0.044, -0.018) | -0.280 | (-0.398, -0.162) | <0.001 |
| Lateral occipital | 12.977 | <0.001 | <0.001 | -0.202 | (-0.309, -0.095) | -0.261 | (-0.399, -0.123) | <0.001 |
| Fusiform | 12.607 | <0.001 | <0.001 | -0.122 | (-0.188, -0.055) | -0.253 | (-0.391, -0.115) | <0.001 |
| Nucleus accumbens | 26.785 | <0.001 | <0.001 | -0.010 | (-0.015, -0.004) | -0.225 | (-0.354, -0.097) | 0.001 |
| Hippocampus | 46.006 | <0.001 | <0.001 | -0.045 | (-0.069,-0.021) | -0.219 | (-0.337, -0.102) | <0.001 |
| Inferior temporal | 19.804 | <0.001 | <0.001 | -0.120 | (-0.195, -0.045) | -0.212 | (-0.345, -0.079) | 0.002 |
| Rostral middle frontal | 10.788 | <0.001 | <0.001 | -0.280 | (-0.469, -0.089) | -0.205 | (-0.345, -0.066) | 0.004 |
| Putamen | 27.299 | <0.001 | <0.001 | -0.066 | (-0.108, -0.024) | -0.200 | (-0.328, -0.073) | 0.002 |
| Inferior parietal | 19.94 | <0.001 | <0.001 | -0.161 | (-0.274, -0.047) | -0.188 | (-0.321, -0.055) | 0.006 |
| Choroid plexus | 4.525 | 0.004 | 0.038 | 0.014 | (0.002, 0.026) | 0.172 | (0.027, 0.317) | 0.020 |
| Caudal middle frontal | 5.884 | 0.001 | 0.010 | -0.080 | (-0.149, -0.011) | -0.167 | (-0.311, -0.024) | 0.023 |
| Superior frontal | 9.248 | <0.001 | <0.001 | -0.177 | (-0.331, -0.024) | -0.163 | (-0.304, -0.022) | 0.024 |
| Superior parietal | 7.487 | <0.001 | 0.001 | -0.148 | (-0.281, -0.015) | -0.158 | (-0.300, -0.016) | 0.030 |
| Precuneus | 16.454 | <0.001 | <0.001 | -0.084 | (-0.160, -0.008) | -0.150 | (-0.285, -0.015) | 0.030 |

Regression model: ROI volume ~ clinical status + age + sex

CI = confidence interval, ROI = region of interest.

Supplementary Table S5. Relationships between ROI volume, clinical status, and DSMSE

| **ROI predictor** | ***b*** | **95% CI for *b*** | **β** | **95% CI for β** | ***p*-value** |
| --- | --- | --- | --- | --- | --- |
| *Main effect of volume (clinical status reference group is cognitively stable)* | | | | | |
| Amygdala | 84.940 | (16.259, 153.620) | 0.191 | (0.037, 0.345) | 0.016 |
| Inferior temporal | 15.936 | (4.6778, 27.194) | 0.182 | (0.053, 0.311) | 0.006 |
| Fusiform | 15.358 | (2.371, 28.344) | 0.149 | (0.023, 0.276) | 0.021 |
| Paracentral | -25.163 | (-47.596, -2.730) | -0.133 | (-0.252, -0.014) | 0.028 |
| *Main effect of volume (clinical status reference group is cognitively impaired)* | | | | | |
| Inferior temporal | 50.313 | (20.859, 79.766) | 0.575 | (0.037, 0.345) | 0.001 |
| Superior frontal | 18.821 | (3.958, 33.684) | 0.415 | (0.053, 0.311) | 0.013 |
| Caudal anterior cingulate | 204.735 | (40.200, 369.270) | 0.405 | (0.023, 0.276) | 0.015 |
| Entorhinal | 105.583 | (15.202, 195.964) | 0.373 | (-0.252, -0.014) | 0.022 |
| Insula | 71.769 | (19.778, 123.761) | 0.364 | (0.100, 0.628) | 0.007 |
| Precuneus | 29.556 | (2.153, 56.960) | 0.335 | (0.024, 0.646) | 0.035 |
| *Interaction effect of volume × clinical status (clinical status reference group is cognitively stable)* | | | | | |
| Insula | 67.967 | (10.827, 125.108) | 1.224 | (0.195, 2.253) | 0.020 |
| Superior frontal | 18.304 | (2.496, 34.113) | 1.136 | (0.155, 2.117) | 0.023 |
| Inferior temporal | 34.377 | (3.124, 65.629) | 1.031 | (0.094, 1.968) | 0.031 |
| Caudal anterior cingulate | 214.092 | (38.659, 389.526) | 0.969 | (0.175, 1.763) | 0.017 |
| Precuneus | 29.947 | (0.322, 59.572) | 0.774 | (0.008, 1.539) | 0.048 |

Regression model: DSMSE ~ ROI volume + clinical status + ROI volume × clinical status + age + sex

CI = confidence interval, DSMSE = Down Syndrome Mental Status Exam, ROI = region of interest.

Supplementary Table S6. Relationships between ROI volume, clinical status, and total recall score

| **ROI predictor** | $b$ | **95% CI for** $b$ | $\beta$ | **95% CI for** $\beta$ | $p$**-value** |
|---|---|---|---|---|---|
| *Main effect of volume (clinical status reference group is cognitively stable)* | | | | | |
| Entorhinal | 18.170 | (5.757, 30.584) | 0.184 | (0.058, 0.309) | 0.004 |
| Amygdala | 28.493 | (3.581, 53.406) | 0.173 | (0.022, 0.324) | 0.025 |
| Inferior temporal | 5.506 | (1.365, 9.648) | 0.172 | (0.043, 0.302) | 0.009 |
| Lateral occipital | 3.336 | (0.228, 6.443) | 0.146 | (0.010, 0.282) | 0.036 |
| *Main effect of volume (clinical status reference group is cognitively impaired)* | | | | | |
| Caudal middle frontal | -25.326 | (-40.769, -9.883) | -0.705 | (-1.135, -0.275) | 0.001 |
| Fusiform | 24.514 | (8.860, 40.168) | 0.656 | (0.237, 1.074) | 0.002 |
| Inferior temporal | 20.892 | (6.471, 35.314) | 0.654 | (0.203, 1.106) | 0.005 |
| Entorhinal | 60.855 | (26.367, 95.343) | 0.615 | (0.266, 0.963) | 0.001 |
| Superior temporal | 14.655 | (2.931, 26.380) | 0.505 | (0.101, 0.909) | 0.015 |
| Caudate | 46.897 | (11.355, 82.440) | 0.480 | (0.116, 0.844) | 0.010 |
| Amygdala | 74.781 | (19.288, 130.274) | 0.454 | (0.117, 0.790) | 0.008 |
| Temporal pole | 31.847 | (8.626, 55.068) | 0.414 | (0.112, 0.715) | 0.007 |
| Middle temporal | 11.454 | (0.343, 22.566) | 0.407 | (0.012, 0.803) | 0.043 |
| Hippocampus | 35.963 | (6.577, 65.349) | 0.400 | (0.073, 0.726) | 0.017 |
| Lateral orbitofrontal | 18.837 | (4.539, 33.134) | 0.384 | (0.092, 0.675) | 0.010 |
| Medial orbitofrontal | 20.561 | (0.592, 40.530) | 0.294 | (0.008, 0.579) | 0.044 |
| *Interaction effect of volume × clinical status (clinical status reference group is cognitively stable)* | | | | | |
| Fusiform | 23.094 | (6.783, 39.406) | 1.551 | (0.456, 2.647) | 0.006 |
| Inferior temporal | 15.386 | (0.473, 30.299) | 1.246 | (0.038, 2.454) | 0.043 |

| | | | | | |
|---|---|---|---|---|---|
| Caudal middle frontal | -24.401 | (-40.462, -8.340) | -1.034 | (-1.715, -0.354) | 0.003 |
| Entorhinal | 42.684 | (6.085, 79.284) | 0.655 | (0.093, 1.217) | 0.022 |
| Temporal pole | 27.655 | (2.362, 52.948) | 0.584 | (0.050, 1.118) | 0.032 |

Regression model: Total recall score ~ ROI volume + clinical status + ROI volume × clinical status + age + sex
CI = confidence interval, ROI = region of interest.

Supplementary Table S7. Relationships between ROI volume, clinical status, and free recall score

| **ROI predictor** | ***b*** | **95% CI for *b*** | **β** | **95% CI for β** | ***p*-value** |
|---|---|---|---|---|---|
| *Main effect of volume (clinical status reference group is cognitively stable)* | | | | | |
| Amygdala | 51.522 | (22.907, 80.136) | 0.279 | (0.124, 0.435) | <0.001 |
| Inferior temporal | 7.206 | (2.381, 12.032) | 0.202 | (0.067, 0.337) | 0.004 |
| Entorhinal | 15.235 | (0.481, 29.989) | 0.138 | (0.004, 0.271) | 0.043 |
| Paracentral | -9.612 | (-19.136, -0.088) | -0.131 | (-0.260, -0.001) | 0.048 |
| *Main effect of volume (clinical status reference group is cognitively impaired)* | | | | | |
| Temporal pole | 29.130 | (2.190, 56.069) | 0.338 | (0.025, 0.651) | 0.034 |
| Medial orbitofrontal | 24.949 | (1.848, 48.049) | 0.319 | (0.024, 0.613) | 0.034 |

Regression model: Free recall score ~ ROI volume + clinical status + ROI volume × clinical status + age + sex

CI = confidence interval, ROI = region of interest.

Supplementary Table S8. Relationships between ROI volume, clinical status, and cued recall score percentage

| **ROI predictor** | $b$ | **95% CI for** $b$ | $\beta$ | **95% CI for** $\beta$ | $p$**-value** |
|---|---|---|---|---|---|
| *Main effect of volume (clinical status reference group is cognitively stable)* | | | | | |
| Entorhinal | 0.640 | (0.166, 1.114) | 0.174 | (0.045, 0.302) | 0.008 |
| Lateral occipital | 0.125 | (0.008, 0.242) | 0.147 | (0.009, 0.284) | 0.037 |
| Caudal anterior cingulate | 0.920 | (0.056, 1.784) | 0.141 | (0.008, 0.273) | 0.037 |
| *Main effect of volume (clinical status reference group is cognitively impaired)* | | | | | |
| Fusiform | 0.831 | (0.239, 1.423) | 0.596 | (0.171, 1.021) | 0.006 |
| Caudal middle frontal | -0.777 | (-1.364, -0.190) | -0.581 | (-1.019, -0.142) | 0.010 |
| Inferior temporal | 0.603 | (0.052, 1.154) | 0.507 | (0.044, 0.970) | 0.032 |
| Superior temporal | 0.537 | (0.093, 0.981) | 0.497 | (0.086, 0.908) | 0.018 |
| Entorhinal | 1.807 | (0.491, 3.123) | 0.490 | (0.133, 0.847) | 0.007 |
| Caudate | 1.453 | (0.108, 2.797) | 0.399 | (0.030, 0.769) | 0.034 |
| Lateral orbitofrontal | 0.590 | (0.048, 1.132) | 0.323 | (0.026, 0.619) | 0.033 |
| *Interaction effect of volume × clinical status (clinical status reference group is cognitively stable)* | | | | | |
| Fusiform | 0.784 | (0.167, 1.402) | 1.414 | (0.301, 2.526) | 0.013 |
| Caudal middle frontal | -0.758 | (-1.368, -0.148) | -0.862 | (-1.556, -0.168) | 0.015 |

Regression model: Cued recall score percentage ~ ROI volume + clinical status + ROI volume × clinical status + age + sex

CI = confidence interval, ROI = region of interest.

### Supplementary Figures

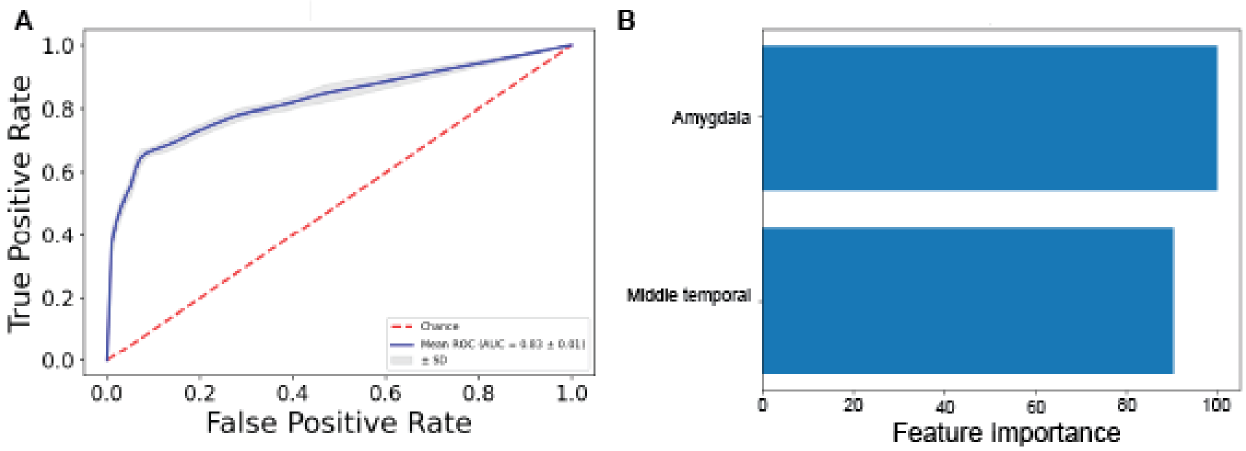


**Supplementary Figure S1. Random forest classification of clinical status.** (A) Bootstrapped ROC curve for the third model containing the two most important features from the second model. (B) Gini feature importance for the third model indicated that the top two features, amygdala and middle temporal gyrus, remained in the same rank order of importance. AUC = area under the curve, ROC = receiver operating characteristic, SD = standard deviation.

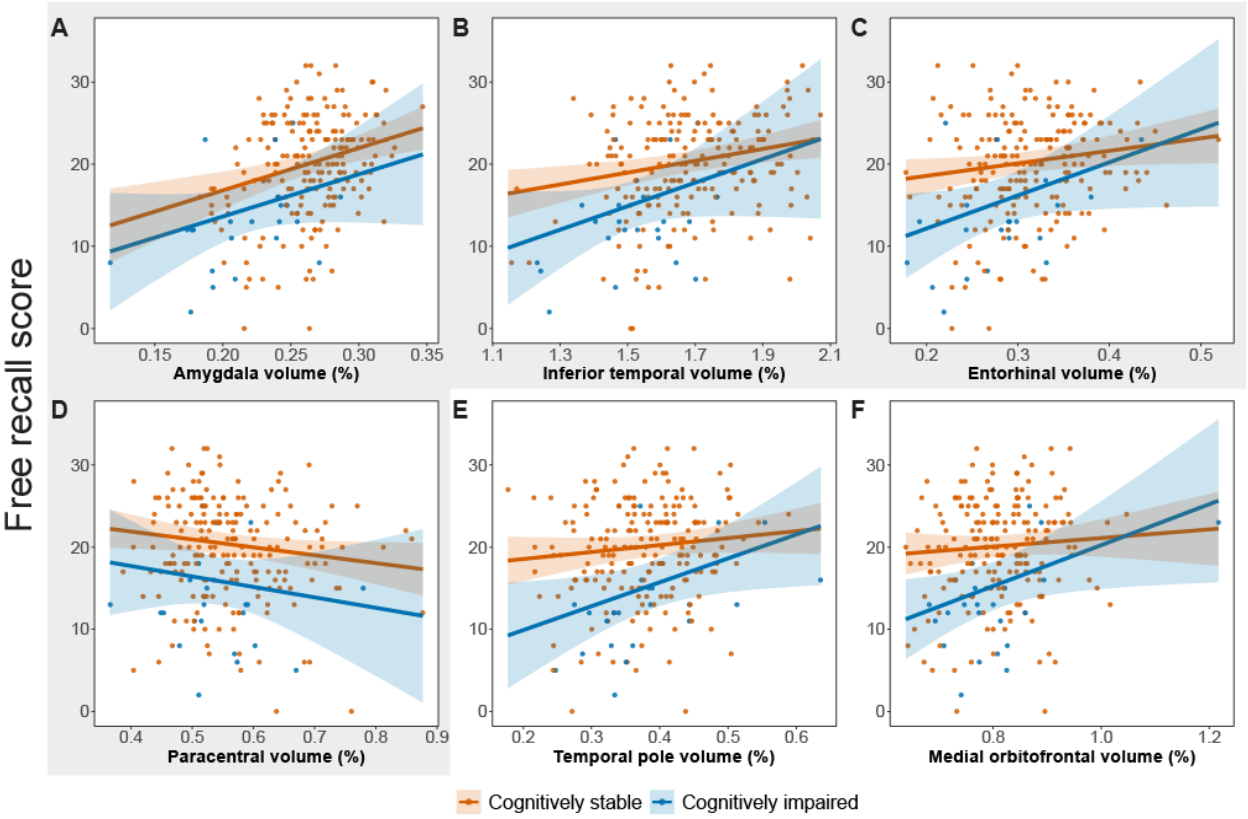


**Supplementary Figure S2. Significant relationships between normalized ROI volumes and FRS.** Linear regression estimates, with 95% confidence intervals, are adjusted for age (held at mean-centered age) and sex (held at female), while data points represent unadjusted values. (A-D) In the CS group only, amygdala, inferior temporal cortex, and entorhinal cortex volume was positively associated with FRS, while paracentral gyrus volume was negatively associated with FRS. Gray shaded box added to highlight effects within the CS group. (E-F) In the CI group only, temporal pole and medial orbitofrontal volume was positively associated with FRS. CI = cognitively impaired, CS = cognitively stable, FRS = free recall score, ROI = region of interest.

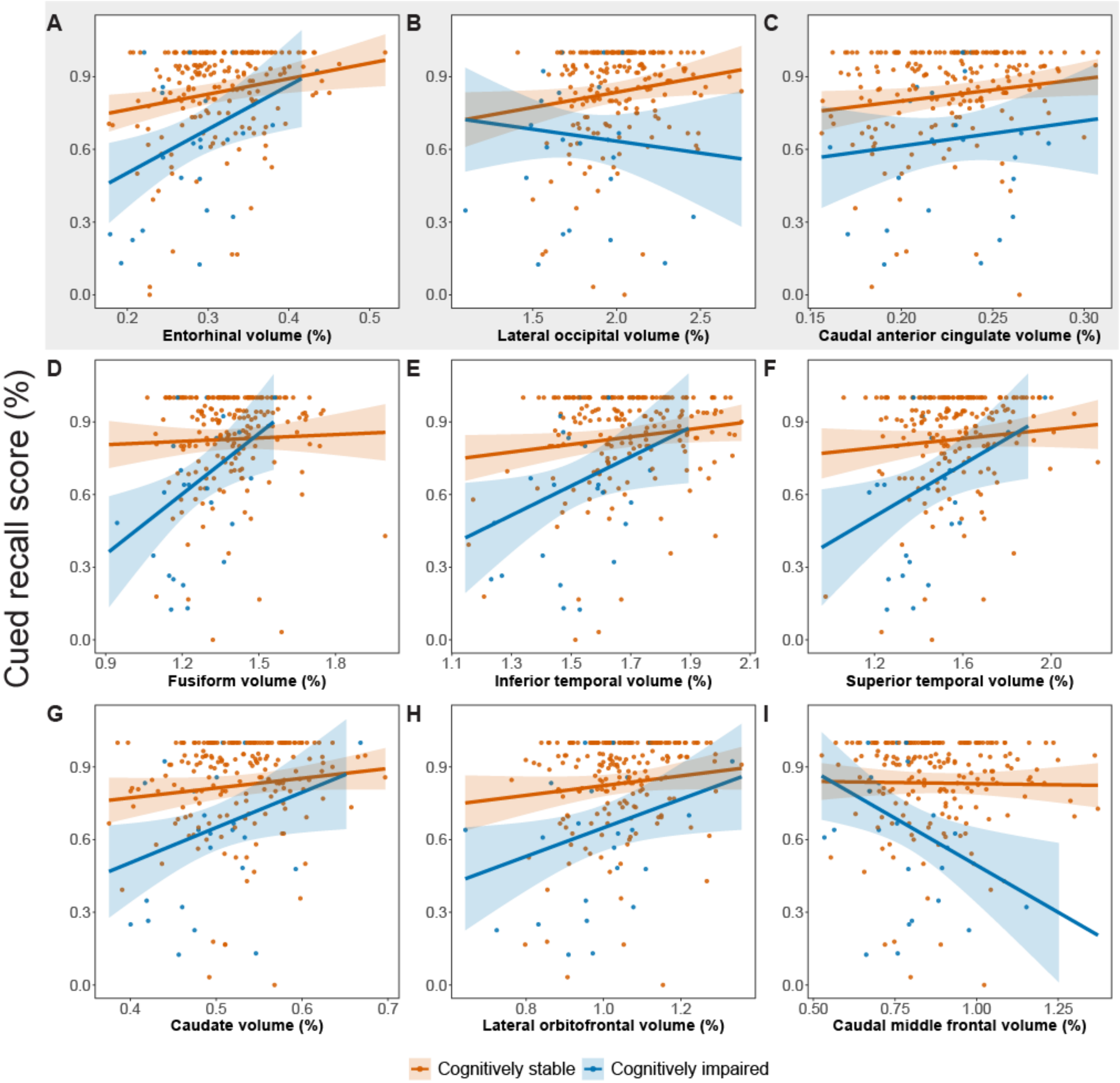


**Supplementary Figure S3. Significant relationships between normalized ROI volumes and CRS percentage.** Linear regression estimates, with 95% confidence intervals, are adjusted for age (held at mean-centered age) and sex (held at female), while data points represent unadjusted values. (A) Both CS and CI groups exhibited a positive association between entorhinal cortex and CRS percentage. (B-C) In the CS group only, lateral occipital cortex and caudal anterior cingulate cortex volume was positively associated with CRS percentage. Gray shaded box added to highlight effects within the CS group. (D-I) In the CI group only, there was a positive association between several cortical and subcortical ROIs and CRS percentage, as well as a negative association between caudal middle frontal gyrus volume and CRS percentage. CI = cognitively impaired, CS = cognitively stable, CRS = cued recall score, ROI = region of interest.
